# Exploring Gene Expression Regulation Through *cis* and *trans* Variations in *Drosophila serrata* Males and Females

**DOI:** 10.64898/2026.12.14.774058

**Authors:** Scott L. Allen, Sean Purcell, Stephen F. Chenoweth

## Abstract

Regulatory variation in gene expression is a fundamental driver of phenotypic evolution, most strikingly in the evolution of sexual dimorphism. Despite sharing a genome, males and females can vary so radically in morphology, physiology, and behaviour that they may be mistaken for unrelated organisms. Understanding the genetic basis of this dimorphism requires dissecting regulatory architecture. While local *cis*-regulatory changes are hypothesised to dominate long-term evolutionary divergence due to lower pleiotropic constraints, early intraspecific studies suggested *trans*-acting variation may prevail over shorter timescales owing to a larger mutational target size. Although, several studies have observed an abundance of sex-dependent *cis*-regulatory variation, systematic genome-wide comparisons of sex-dependent *cis*- and *trans*-regulation remain critically lacking. Here, we have conducted a cross between two genetically distinct, highly homozygous inbred lines from a natural population of the Australian fruit fly *Drosophila serrata*. We utilised parent-offspring allele-specific expression and a novel mixed-effects modelling framework to separate and quantify sex-independent and sex-dependent *cis* and *trans* regulatory effects across the autosomes. *Cis*-only variation dramatically dominates over *trans*-only variation in both sex-independent and sex-dependent contexts, reinforcing that *cis* variants are less deleterious and more likely to persist as standing genetic variation. Importantly, among sex-dependent regulatory variants, sex-limited regulation (effects present in only one sex) is highly prevalent compared to sex-magnitude differences. This result indicates that genomes may resolve intralocus sexual conflict through modular, sex-limited *cis*-regulatory switches, which is arguably the least constrained evolutionary pathway to decouple sex-specific phenotypes without disrupting shared *trans*-acting networks.

**Significance statement:** Males and females share nearly identical genomes yet evolve striking differences through gene regulation, leaving open how populations resolve conflicting evolutionary pressures between the sexes without disrupting shared biological networks. In a natural population of fruit flies (*Drosophila serrata*), we found that gene expression differences are overwhelmingly driven by local DNA regulatory (*cis*) changes rather than broadly acting regulatory factors (*trans*), and that sex-dependent effects predominantly operate in only one sex. These results reveal that modular, sex-limited local switches allow evolutionary conflicts between males and females to be resolved within populations while minimising harmful side effects across the broader genome.

## Introduction

Phenotypic diversity was long assumed to stem primarily from coding sequence mutations that alter protein structure (Carroll 2005; Wray, et al. 2003). However, the discovery that closely related species share nearly identical protein-coding sequence presented an evolutionary incongruity. This prompted a major paradigm shift, which hypothesised that regulatory variation in gene expression was the fundamental driver of phenotypic evolution (King and Wilson 1975). Perhaps the most striking example of the power of regulatory variation is the evolution of sexual dimorphism (Bonduriansky and Chenoweth 2009; Parker and Partridge 1998; Rice 1984; van Doorn 2009). Despite sharing a genome, males and females can vary so radically in morphology, physiology, and behaviour that they appear to belong to different species. Because the underlying DNA sequence is largely identical between the sexes, this dramatic dimorphism is achieved almost entirely through sex-biased gene expression altering when, where, and to what level shared genes are expressed in males and females (Ellegren and Parsch 2007; Parsch and Ellegren 2013; Pennell, et al. 2024).

Variation in gene expression, whether within or between the sexes, populations, or species, can arise from two main sources: *cis*-acting factors, which are differences in the regulatory DNA sequence near a gene (such as in its promoter or enhancer sequences) that directly influence that gene’s expression; and *trans*-acting factors, which are diffusible molecules such as transcription factors that bind to *cis-*regulatory sequences and can affect the expression of multiple genes (Emerson and Li 2010; Hill, et al. 2021; Wray, et al. 2003). For instance, a mutation within an enhancer sequence (a *cis*-acting factor) might prevent a transcription factor from binding, altering the expression of only that local gene (Wittkopp and Kalay 2011). In contrast, a mutation in the gene encoding the transcription factor itself (a *trans*-acting factor) simultaneously alters expression of every target gene containing its binding sequence (Vande Zande, et al. 2022; Wray, et al. 2003).

Because *trans*-acting regulatory mutations tend to influence multiple genes, they are more likely to be pleiotropic (affect multiple traits) (Hill, et al. 2021; Vande Zande, et al. 2022; Wray, et al. 2003) and thus more likely to be overall deleterious (Signor and Nuzhdin 2018);Vande Zande, 2022 #4354;Vande Zande, 2022 #4362}. To account for early observations that *trans*-regulatory variation dominates standing polymorphism within species, while *cis*-regulatory variation preferentially drives interspecific divergence (Hill, et al. 2021; Wittkopp, et al. 2008), researchers hypothesised that a larger mutational target size generates an excess of transient *trans*-acting input, whereas lower pleiotropic constraints permits the preferential fixation of *cis*-regulatory changes over time. This interspecific prediction has largely held in comparisons between *Drosophila* species (Coolon, et al. 2014; Wittkopp, et al. 2008) and yeast (Metzger, et al. 2017). However, contrary to the classic expectation that *trans*-variation dominates within-species, a recent review found that among approximately half of the 37 intraspecific studies displayed a predominance is *cis*-acting variation (Durkin and Nachman 2025). This discrepancy was hypothesised to stem from a technical artifact: whole-organism studies tend to be biased towards detecting *trans* variation, perhaps due to differences in cellular composition, whereas tissue-specific studies tend to report more *cis* variation (Durkin and Nachman 2025).

In addition to acting independently, *cis*- and *trans*-regulatory elements can interact in complex ways. When both act in the same direction to amplify gene expression, they produce synergistic (*cis* + *trans*) effects; when they act in opposing directions, they can result in compensatory (*cis* × *trans*) effects that mask expression differences (Coolon, et al. 2014; Landry, et al. 2005; Signor and Nuzhdin 2019; Wittkopp, et al. 2004, 2008). While *cis* × *trans* has been be commonly observed, particularly in interspecific F1 hybrids, and has led to the hypothesis that regulation of gene expression is under stabilising selection (Landry, et al. 2005; Metzger, et al. 2017; Wittkopp, et al. 2008), support for this hypothesis is mixed (Fraser 2019; Mattioli, et al. 2020; Zhang and Emerson 2019). Another layer of complexity arises when mutations have opposite regulatory effects between sexes: sex-opposite regulation occurs when the same genetic variant increases expression in one sex but decreases it in the other (Grieshop and Arnqvist 2018; Mishra, et al. 2024). Such opposing regulatory responses in males and females have been hypothesised as a major component in the maintenance of genetic variation, but it’s prevalence in unclear (Grieshop, et al. 2024). Indeed, models of intralocus sexual conflict predict a ‘twin-peaks’ pattern where standing genetic variation is maintained primarily at moderately sex-biased loci, where opposing selective pressures balance across the sexes, whereas collapses as sex-bias becomes extreme or vanishes (Cheng and Kirkpatrick 2016).

Because males and females share virtually the same autosomal genome, the evolution of sexual dimorphism and resolution of intralocus sexual conflict relies heavily on sex-dependent regulatory variation (Bonduriansky and Chenoweth 2009; van Doorn 2009). Sex-dependent regulatory variation occurs when the expression effect size or direction of a genetic variant differs between the sexes, enabling the genome to decouple male and female expression levels and generate sex-biased gene expression (Ellegren and Parsch 2007; Parsch and Ellegren 2013; Pennell, et al. 2024). For instance, a sex-dependent *cis*-regulatory mutation in a promoter or enhancer might alter its binding affinity for a sex-differentiated modifier (such as *doublesex* or sex hormone receptors), adjusting gene expression in one sex without altering expression in the other. In contrast, a sex-dependent *trans*-regulatory mutation generates sex-biased gene expression by altering the abundance or activity of a diffusible factor specifically in one sex, propagating downstream expression changes across an entire network of target genes. Given that sex-dependent *trans*-acting mutations alter shared network regulators and are predicted to carry heavy multi-locus pleiotropic costs (Schaefke, et al. 2013; Vande Zande, et al. 2022), one could predict that sex-dependent cis-regulatory changes should dominate standing polymorphism and divergence between the sexes.

While the prediction that sex-dependent *cis* regulation should be prevalent is supported by preliminary findings in *Drosophila melanogaster* (Massouras, et al. 2012; Mishra, et al. 2024; Puixeu, et al. 2023), systematic comparisons of sex-specific *cis* and *trans* regulation across the whole genome remain lacking. Existing eQTLs studies have either focussed exclusively on *cis* effects (Massouras, et al. 2012), evaluated *trans* effects in restricted, non-random subsets of genes (Stocks, et al. 2015), or inferred regulatory modes indirectly through chromosome-specific selection experiments (Grieshop, et al. 2025). Similarly, parent-hybrid allele-specific expression (ASE) studies have yet to bridge this gap; these designs either focus entirely on mapping *cis*-regulatory allelic imbalance (Mishra, et al. 2024) or, when estimating *trans* effects, lack sex-by-*trans* interactions, ultimately limiting their sex-specific models to sex-dependent *cis* (Puixeu, et al. 2023). Consequently, whether sex-dependent *cis* variation predominates over sex-dependent *trans* across the genome remains an open question.

In this study, we investigate the regulatory architecture of gene expression in *Drosophila serrata*, an Australian fruit fly that, like *D. melanogaster*, is a natural and metropolitan generalist (Schiffer, et al. 2004) but diverged from it approximately 40 million years ago. We performed a cross between two highly inbred lines derived from a single natural population and used RNA sequencing to profile gene expression in both the parental (F0) and offspring (F1) generations to measure allele-specific expression and infer the mode of regulatory variation (McManus, et al. 2010; Wittkopp, et al. 2004). To capture the complexity of sex-dependent regulation, we developed a novel mixed-effects modelling framework to estimate not only *cis* and *trans* effects, but also sex-dependent cis (SDcis) and sex-dependent trans (SDtrans) effects, for as many genes as possible, limited only by the presence of informative SNPs between parental lines. Our framework estimates sex-dependent and sex-independent *cis* and *trans* effects, enabling tests of their prevalence, compensatory interactions, and contribution to sex-biased expression, providing a comprehensive view of regulatory variation within this species.

## Results

### Broad classification of regulatory variation across autosomal genes

In our analysis of 5,942 autosomal genes with polymorphisms between the parental lines, we found that regulatory variation was reasonably common (Figure 1). Broadly, 52% of these genes (3,074) exhibit some form of regulatory variation (i.e. *cis*, *trans*, or both), regardless of sex-dependence. Sex-independent *cis*-regulatory variation is notably prevalent, affecting 32% of genes tested (1,893). This was followed by genes displaying sex-dependent *cis* (SDcis) with 12% of genes (702). Rare classes of regulatory variation included those with both sex-independent *cis* and sex-independent *trans* at 3% of genes (173), those with sex-independent *trans* only at 2.5% of genes (154), and those with a combination of SDcis and sex-independent *trans* at 1.5% of genes (76). Very rare cases included genes displaying both sex-independent *cis* and sex-dependent *trans* (SDtrans) at 0.5% of genes (29), those with both SDcis and SDtrans at 0.5% of genes (24), and those with SDtrans only at 0.5% of genes (23).

**Fig. 1:**
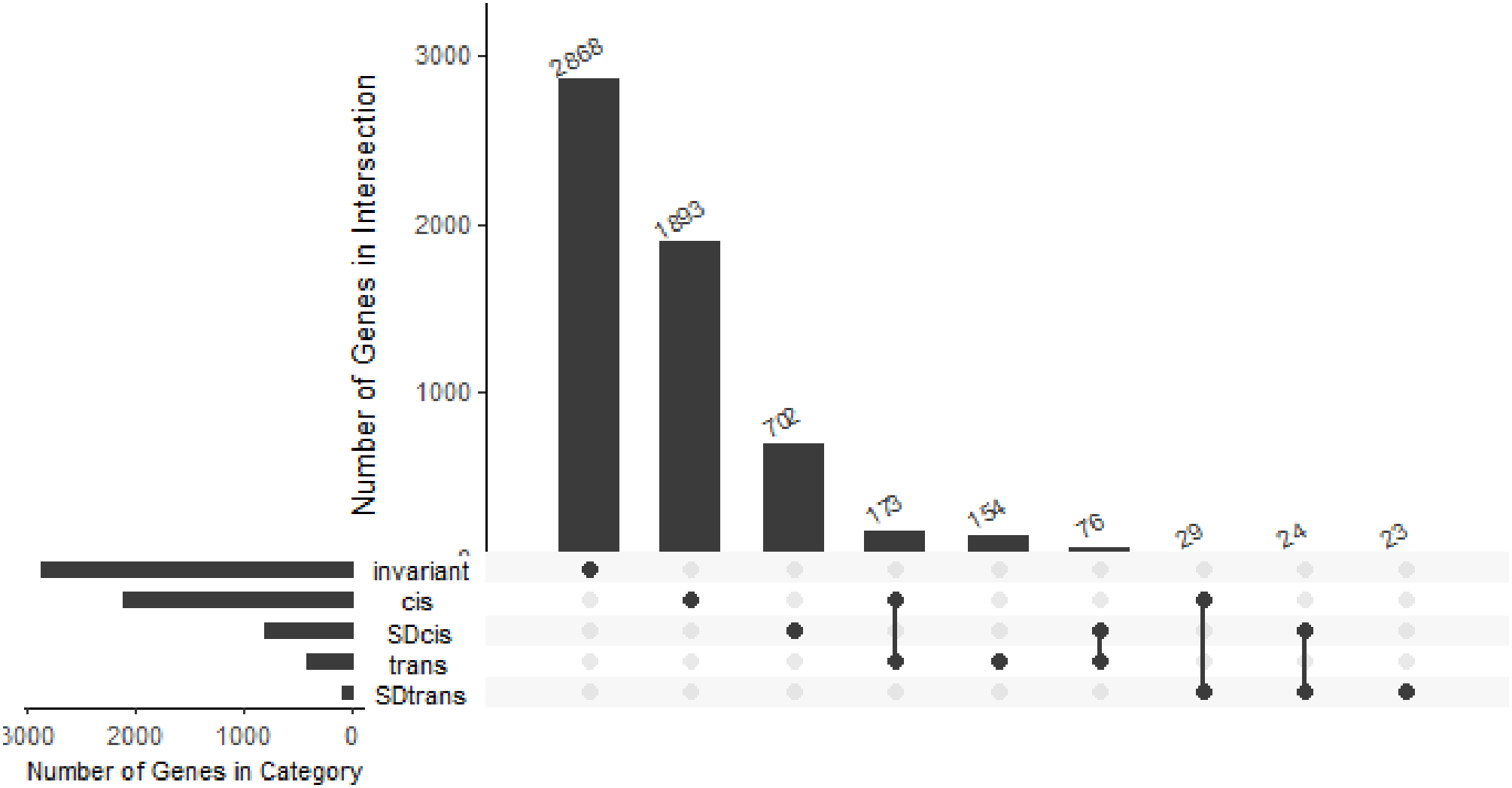
UpSet plot illustrating the intersections among regulatory variation categories in 5,942 genes. The plot displays the number of genes lacking regulatory variation (invariant), exhibiting sex-independent *cis*-regulatory variation (*cis*), sex-dependent *cis*-regulatory variation (SDcis), sex-independent *trans*-regulatory variation (*trans*), and sex-dependent *trans*-regulatory variation (SDtrans). Horizontal bars represent the total count for each regulatory category and vertical bars the size of each intersection (demarked by connected points between categories), highlighting the prevalence and overlap of regulatory mechanisms affecting gene expression.

### Sex-independent *cis* and *trans* regulatory variation

Among the 2,220 genes with sex-independent *cis* and/or *trans* regulatory variation, *cis* regulation was notably more common than *trans* regulation (Figure 2D). In total, 1,893 genes displayed significant *cis* regulation only (Figures 2A). A small subset of 154 genes showed significant *trans* regulation alone (Figures 2B). Finally, 173 genes exhibited both *cis* and *trans* regulation (Figures 2C), where expression was influenced by both *cis* and *trans* regulatory elements. Within this group, 101 genes displayed *cis* + *trans* regulation, where the *cis* and *trans* effects were aligned, both favouring the same allele and resulting in a cumulative effect that enhanced the expression of one allele over the other. In contrast, 72 genes showed *cis* × *trans* regulation, where the *cis* and *trans* effects acted in opposition to each other, each favouring a different allele. Such interactions between *cis* and *trans* regulatory elements can lead to complex expression patterns, potentially balancing or even dampening the effect of one regulatory influence against the other.

**Fig. 2:**
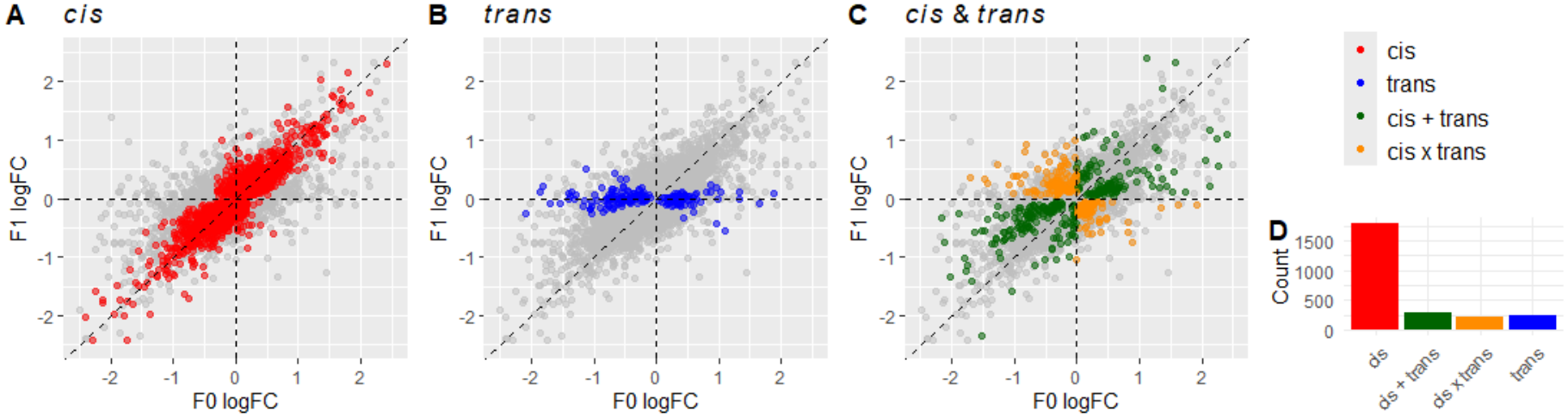
Scatter plots of sex-independent regulatory variation. Each panel shows the relationship between allele-specific expression (ASE) in the F0 parental homozygotes (x-axis) and F1 heterozygotes (y-axis), measured as log2 fold change of parental allele A over parental allele B (logFC). (A) sex-independent *cis* regulation, (B) sex-independent *trans* regulation, and (C) sex-independent *cis* and *trans* regulation. Grey points in A)-C) correspond to genes with other regulatory modes. The dashed diagonal line represents equal ASE between the F0 and F1 generations, while the horizontal and vertical dashed lines represent no ASE in the F0 and F1 generations, respectively. Counts of each sex-independent regulatory mode are displayed in D) where red bars are sex-independent *cis*, blue bars are sex-independent trans, green bars are cases where the *cis* and *trans* effects favour greater expression of the same allele, and orange bars are cases where the *cis* and *trans* effects favour expression of the opposite allele.

### Sex-dependent *cis* regulatory variation

Overall, 802 genes displayed SDcis regulatory variation (Figure 3), whether in combination with *trans* (68 genes) or SDtrans (8 genes). Among these, the majority (633 genes; 78.9%) exhibited extreme SDcis. This comprised 496 genes with sex-limited cis regulation, 285 female-only, where the *cis* effect was exclusive to females, and 211 male-only, where the *cis* effect was exclusive to males, and 137 genes displaying sex-opposite *cis* effects, where the direction of the *cis* effect was reversed between the sexes. The remaining 169 genes (21.1%) exhibited magnitude differences, where the direction of regulation remained consistent between the sexes, but its strength differed, comprising 111 were female-greater and 58 were male-greater genes.

**Fig. 3:**
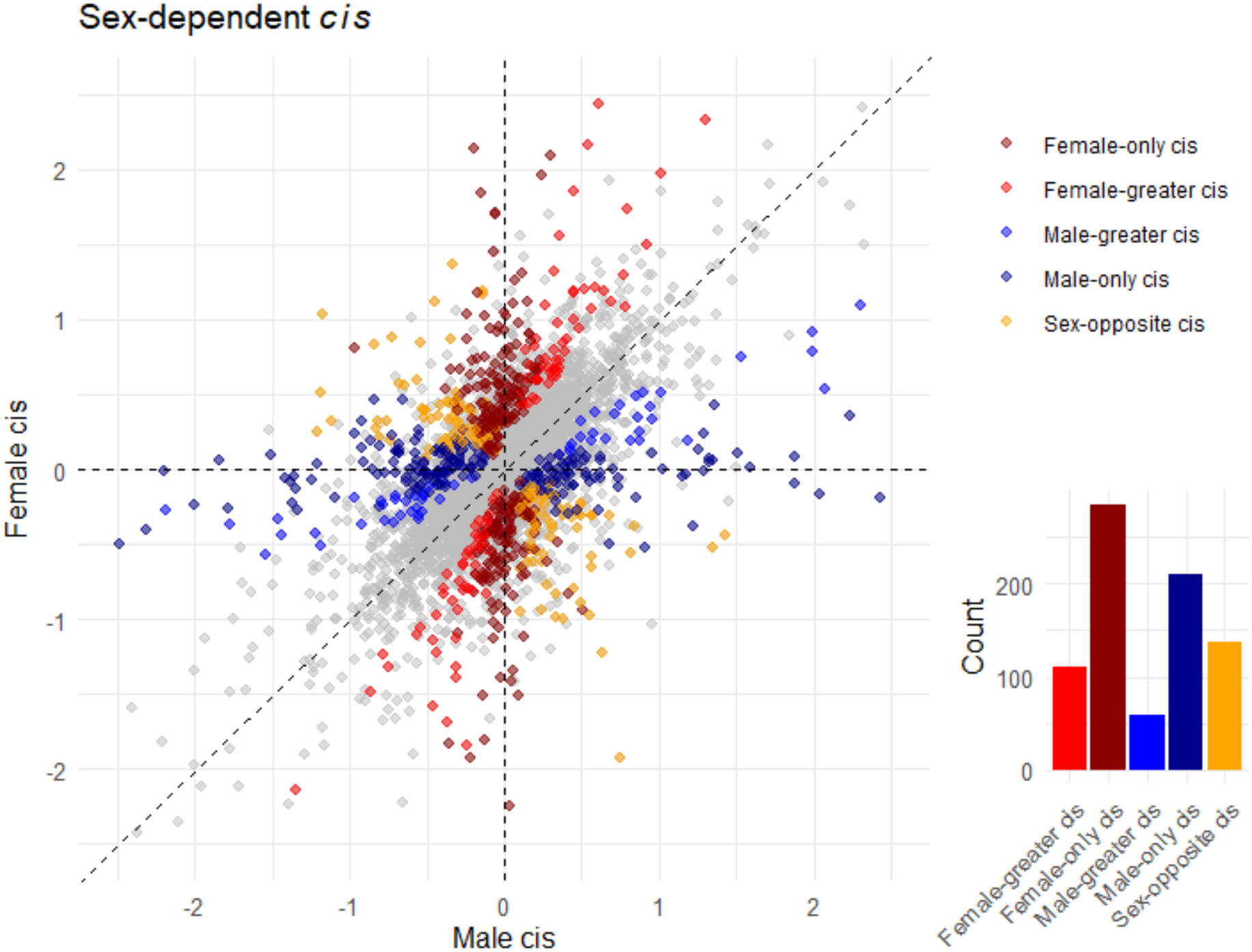
Scatter plot of genes with sex-dependent *cis*-regulation. This plot shows the log_2_ fold change (logFC) of allele-specific expression (ASE) in heterozygote F1 males (x-axis) and heterozygote F1 females (y-axis) for genes classified as having sex-dependent *cis* (SDcis) regulation. Genes are color-coded based on their SDcis regulation patterns: female-greater *cis* (red) exhibit *cis* in both sexes but with greater *cis* in females than males, female-only *cis* (dark red) exhibit *cis* only in females, male-greater *cis* (blue) exhibit *cis* in both sexes but with greater *cis* in males than females, male-only *cis* (dark blue) exhibit *cis* only in males, and sex-opposite *cis* (orange) exhibit opposite patterns of *cis* regulation between males and females (e.g., the allele with greater expression in one sex has lower expression in the other). Grey points represent genes classified as something other than sex-dependent *cis* regulation. The dashed diagonal line represents equal expression of alleles in males and females (e.g. sex-independent *cis*), while the horizontal and vertical dashed lines represent the threshold where allele-specific expression equals zero in females and males, respectively. The figure does not display the full range of data, focusing instead on the majority of points to enhance clarity.

### Sex-dependent *trans* regulatory variation

Overall, 76 genes displayed significant evidence of SDtrans regulatory variation (Figure 4): many in combination with *cis* (29 genes) or SDcis (24 genes). The most striking result was that, similar to genes with SDcis described above, extreme differences between the sexes in *trans* regulatory variation are common (69 genes, 91%); either sex-limited differences in *trans* regulation between males and females (43 genes), with 21 genes exhibiting female-only *trans* regulation 22 genes showed male-only *trans* regulation, and 26 genes exhibited sex-opposite *trans* effects. Of the genes with magnitude differences in SDtrans (7 genes, 9%), 6 were female-greater and 1 was male-greater.

**Fig. 4:**
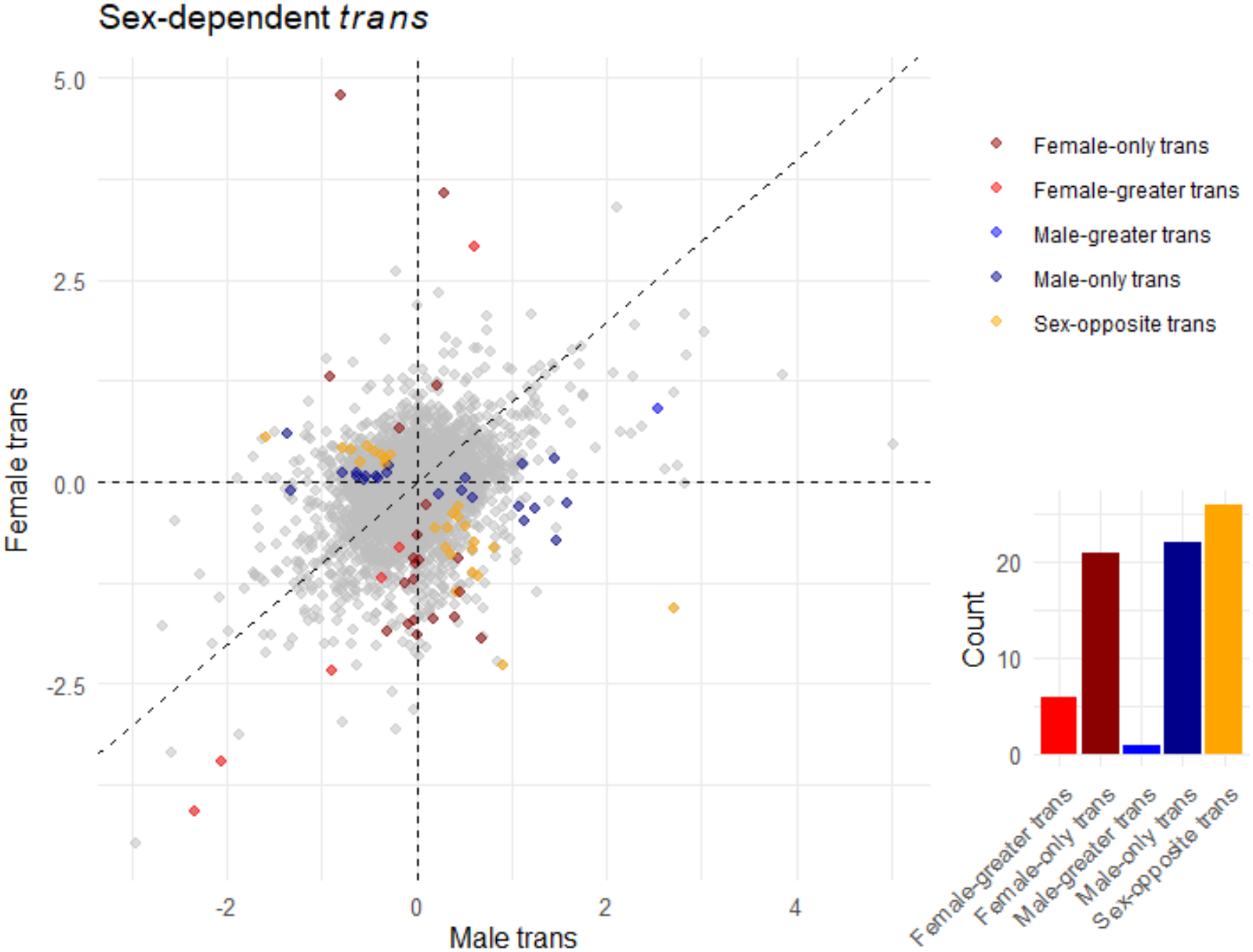
Scatter plot of genes with sex-dependent *trans*-regulation. This plot shows the magnitude of the *trans* effect (measured as the difference between the log2 fold change of the parental F0 generation compared to the heterozygote F1 generation) in males (x-axis) and females (y-axis) for genes classified as having SDtrans regulation. Genes are color-coded based on their SDtrans regulation patterns: female-greater *trans* (red) exhibit *trans* in both sexes but with greater *trans* in females than males, female-only *trans* (dark red) exhibit *trans* only in females, male-greater *trans* (blue) exhibit *trans* in both sexes but with greater *trans* in males than females, male-only *trans* (dark blue) exhibit *trans* only in males, and sex-opposite *trans* (orange) exhibit opposite patterns of *trans* regulation between males and females. Grey points represent genes classified as something other than SDtrans regulation. The dashed diagonal line represents equal *trans* in males and females (e.g. sex-independent *trans*), while the horizontal and vertical dashed lines represent the threshold where *trans* equals zero in females and males, respectively. The figure does not display the full range of data, focusing instead on the majority of points to enhance clarity.

### Relationship between sex-biased gene expression and regulatory variation

To categorise sex-biased gene expression in parental lines without relying on arbitrary FC cutoffs, we used Gaussian mixture modelling of log2 FC distributions to define empirical thresholds(Figure 4A). Across 9,564 expressed autosomal genes, 8,423 (88.1%) showed significant sex-biased expression (Figure 4B).

In partial alignment with the “twin-peaks” prediction that intralocus sexual conflict maintains genetic variation at intermediate sex-bias (Cheng and Kirkpatrick 2016), we observed a relatively high proportion of genes with detectable regulatory variation in moderately female-biased and moderately male-biased (≈ 50%) (Figure 4), whereas both “FB extreme” and “MB extreme” drop sharply to ∼35% and 10%, respectively. In contrast with the prediction, unbiased displayed the highest proportion of genes with regulatory variation (∼55%). A Fisher’s exact test on the contingency table of sex-bias category versus presence or absence of regulatory variation strongly rejects the null hypothesis of equal proportions across categories (p = 0.0005), confirming that the degree of sex-bias is significantly associated with the maintenance of regulatory variation.

## Discussion

### Prevalence *cis*:*trans*

Gene expression is likely the major basis of phenotypic variation (King and Wilson 1975), yet the underlying regulatory mechanisms, particularly within species and between sexes, remain incompletely understood (Durkin and Nachman 2025; Massouras, et al. 2012; Mishra, et al. 2024; Puixeu, et al. 2023; Stocks, et al. 2015). Although *trans* variation was initially observed to dominat within species and cis between species(Coolon, et al. 2014; Emerson and Li 2010; Metzger, et al. 2017; Schaefke, et al. 2013; Wittkopp, et al. 2008), recent review has revealed that approximately half of intraspecific studies exhibited more *cis* than *trans*.

Although allele-specific expression (ASE) approaches generally have lower statistical power to detect *trans* effects (Hill, et al. 2021), we observed that *cis*-only variation was far more common than *trans*-only across both sex-independent (∼12:1) and sex-dependent (∼32:1) contexts, in this population of *D. serrata*. Supporting the hypothesis that *cis-*regulatory polymorphisms are less deleterious and more likely to persist in standing genetic variation.

This finding is particularly striking given the use of whole-body samples, which may be biased towards the detection of *trans* effects (Durkin and Nachman). It suggests that factors beyond experimental design, such as within- versus between-population sampling, may also influence the observed *cis*:*trans* ratio. For example, when classifying the *Drosophila* studies compiled in a recent review (Durkin and Nachman), a clear contrast emerges between evolutionary scales, 75% of intrapopulation studies report a predominance of *cis*-regulation, whereas only 33% of interpopulation studies show *cis*-predominance. Sampling variance may also play a role, as many studies rely on a single cross between two inbred lines, as we have here. While Puixeu, et al. (, who crossed multiple independent lines within a population, found more *cis* than *trans* in all three independent crosses, there was very little overlap in the genes identified as having *cis* and/or *trans* regulation between crosses.

### Prevalence *cis* x *trans* compensation

Interactions between *cis*- and *trans*-regulatory elements can shape gene expression in complex ways. For instance, when both types of regulation act in opposing directions, they can produce compensatory effects that could buffer gene expression, a phenomenon known as *cis* × *trans* compensation. The apparent prevalence of such compensatory interactions between species has led to the hypothesis that gene expression is often under stabilising selection (Coolon, et al. 2014; Hodgins-Davis, et al. 2015; Signor and Nuzhdin 2018). Within species, however, *cis* and *trans* variants are typically polymorphic and not co-inherited, making it unlikely that they are co-selected as fixed pairs unless tightly linked. As a result, the long-term evolutionary significance of *cis* × *trans* compensation remains uncertain, though such interactions may still contribute to expression buffering and the maintenance of cryptic genetic variation (Osada, et al. 2017; Signor and Nuzhdin 2018).

A predominance of compensatory over synergistic *cis*–*trans* interactions has been observed in several *Drosophila* species (Fear, et al. 2016; Kalra, et al. 2024; Suvorov, et al. 2013), as well as in yeast (Schaefke, et al. 2013), mice (Goncalves, et al. 2012), chickens (Wang, et al. 2019), and domesticated cotton (Bao, et al. 2019). In contrast, we observed that among the small number of genes displaying both sex-independent *cis* and *trans* regulatory variation in *D. serrata*, 101 exhibited synergistic (*cis* + *trans*) effects, while 73 showed compensatory (*cis* × *trans*) effects. However, the apparent abundance of compensatory interactions may be partly due to statistical artefacts, particularly in allele-specific expression (ASE) studies. Specifically, because *trans* effects are calculated by subtracting hybrid F1 ASE (*cis*) from parental F0 differences, measurement error in *cis* automatically induces an opposite error in *trans*, generating a false negative correlation between the two (Fraser 2019; Zhang and Emerson 2019). Nonetheless, support for stabilising selection via *cis* × *trans* compensation also comes from other experimental designs, including eQTL studies (Lovell, et al. 2018), gene deletion experiments (Szamecz, et al. 2014), and broader comparative analyses (Signor and Nuzhdin 2019).

### Sex-specific *cis*/*trans* regulation

#### Prevalence SDcis:SDtrans

Sex-biased gene expression is likely a key mechanism for resolving intralocus sexual conflict, allowing males and females to optimise trait expression despite a shared genome (Bonduriansky and Chenoweth 2009; Ingleby, et al. 2014; Price, et al. 2023). The evolution of such expression differences requires sex-specific regulatory changes, which can occur through *cis*- or *trans*-acting mechanisms (Ingleby, et al. 2014; Mishra, et al. 2024; Puixeu, et al. 2023). Understanding the relative contributions of these mechanisms is therefore central to explaining how sexual dimorphism evolves.

Few studies have jointly examined sex-specific *cis*- and *trans*-regulatory variation. Our results indicate that sex-dependent *cis* effects are far more prevalent than sex-dependent *trans* effects (SDcis:SDtrans ≈ 10.6:1). While power to detect SDtrans is lower, relative power differences between *cis* and SDcis versus *trans* and SDtrans should be comparable under our balanced design (Heo and Leon 2010; Leon and Heo 2009). The *cis*:SDcis ratio (∼2.6:1) was smaller than the *trans*:SDtrans ratio (∼5.3:1), reinforcing that SDcis effects are relatively enriched. Together, these results suggest that sex-biased gene expression may evolve mainly through *cis*-regulatory divergence, a mechanism that both mitigates pleiotropic costs and enables precise, tissue- or context-specific modulation of gene activity.

In *Drosophila melanogaster*, early eQTL studies reported widespread sex-dependent *cis* (Massouras, et al. 2012) and *trans* eQTL (Stocks, et al. 2015) effects. However, while these studies are related based on the use of DGRP lines and eQTL analysis, the non-random examination of genes for *trans* regulation in Stocks, et al. (2015) prohibits comparison to the *cis* finding in Massouras, et al. (2012). Recent, ASE studies in *D. melanogaster* have begun addressing this in specific tissues, consistently finding that SDcis is rare in heads but predominates in gonads (Mishra, et al. 2024; Puixeu, et al. 2023). Across both studies, the *cis*:SDcis ratios ranged from 5:1 to 28:1 in heads, but dropped to ∼1:1 to 2:1 in gonads, where up to 94% of genes with *cis* effects displayed sex-dependence. While these studies were capable of detecting *cis* and SDcis regulation, limitations prohibited the estimation of continuous *trans* effects and, consequently, SDtrans variation.

#### Prevalence sex-limited cis & trans

Sex-dependent regulatory variation can arise through *cis* or *trans* and spans four categories: sex-concordant (no difference between sexes), sex-magnitude (differences in effect sizes in the same direction), sex-limited (exclusive to one sex), and sex-opposite (reversed effect directions). Among these, sex-limited regulation is the most effective route to sex-biased expression, enabling one sex to modify gene expression without correlated changes on the other, thereby minimising intralocus sexual conflict (Bonduriansky and Chenoweth 2009; Ingleby, et al. 2014; Price, et al. 2023). In contrast, sex-magnitude effects reduce but do not eliminate constraint, sex-opposite effects can resolve conflict but require more complex genetic changes, and sex-concordant effects maintain conflict.

In *Drosophila serrata*, sex-limited effects predominated among sex-dependent loci, outnumbering sex-magnitude differences ∼3:1 for *cis* and ∼9:1 for *trans*. While identifying sex-dependent regulation was statistically robust in our framework, subdividing these into discrete classes relied on confidence intervals as descriptive guides to mitigage asymmetric power and conservative multiple-testing penalties. Reassuringly, empirical evidence from *D. melanogaster* also indicate that sex-limited effects are common; in the eQTL DGRP, sex-limited *cis*-eQTL were heavily skewed toward males (58% male-limited vs. 17% female-limited) (Massouras, et al. 2012), despite the potential inflation from separate-model testing (Gelman and Stern 2006).

#### Prevalence of sex-opposite cis & trans

Sex-opposite regulatory effects, where males and females preferentially express alternate alleles, are conceptually analogous to sex-specific dominance reversal (SSDR) (Grieshop, et al. 2024). By allowing each sex to favour different alleles at the same locus, this mechanism can at least partially mitigate the cost of a shared genome and may maintain polymorphism under sexually antagonistic selection (Grieshop, et al. 2024; Jordan and Charlesworth 2012; Price, et al. 2023; Reid 2022). Our observations in *D. serrata* reveal sex-opposite *cis*-regulatory effects in approximately 2% of genes tested and sex-opposite *trans* effects in around 0.4%, suggesting that while such patterns do occur, they represent a relatively minor component of sex-dependent regulatory variation in this species. In *D. melanogaster*, sex-opposite *cis*-regulatory effects appear to be rare, with early studies identifying such patterns in fewer than 1% of genes tested (Puixeu, et al. 2023), and more recent, methodologically refined analyses reporting slightly higher estimates of 4–5% (Mishra, et al. 2024). The prevalence of SSDR and sex-opposite regulatory effects in natural populations remains unclear, and further empirical studies are needed to assess their evolutionary significance and frequency across taxa.

### Sex-bias may reflect ongoing IASC

The “Twin Peaks” hypothesis was originally proposed based on observations of elevated DNA sequence polymorphism in moderately sex-biased genes compared to unbiased genes and those with extreme sex-bias, and predicts that intralocus sexual conflict is maintaining this variation through balancing selection (Cheng and Kirkpatrick 2016). This hypothesis has been further extended to include elevated regulatory polymorphisms in moderately sex-biased genes (Mishra, et al. 2024). However, empirical support for this hypothesis has been mixed.

In *D. serrata*, we observe partial support for this model (Figure 5), while regulatory variation was elevated at moderate sex-bias and dropped at extreme bias, it failed to show the predicted depression in unbiased genes. This partial pattern mirrors findings for in *D. melanogaster* where rather than collapsing at unbiased loci as predicted, *cis*-regulatory variation either remained elevated across unbiased and moderately biased genes (Puixeu, et al. 2023) or declined linearly from female-biased to male-biased genes without an intermediate peak (Mishra, et al. 2024). Given that all experiments were based on a very limited sample of genetic variation, typically involving only 1–3 crosses between inbred lines, we are cautious about drawing strong conclusions from these results.

**Fig. 5.**
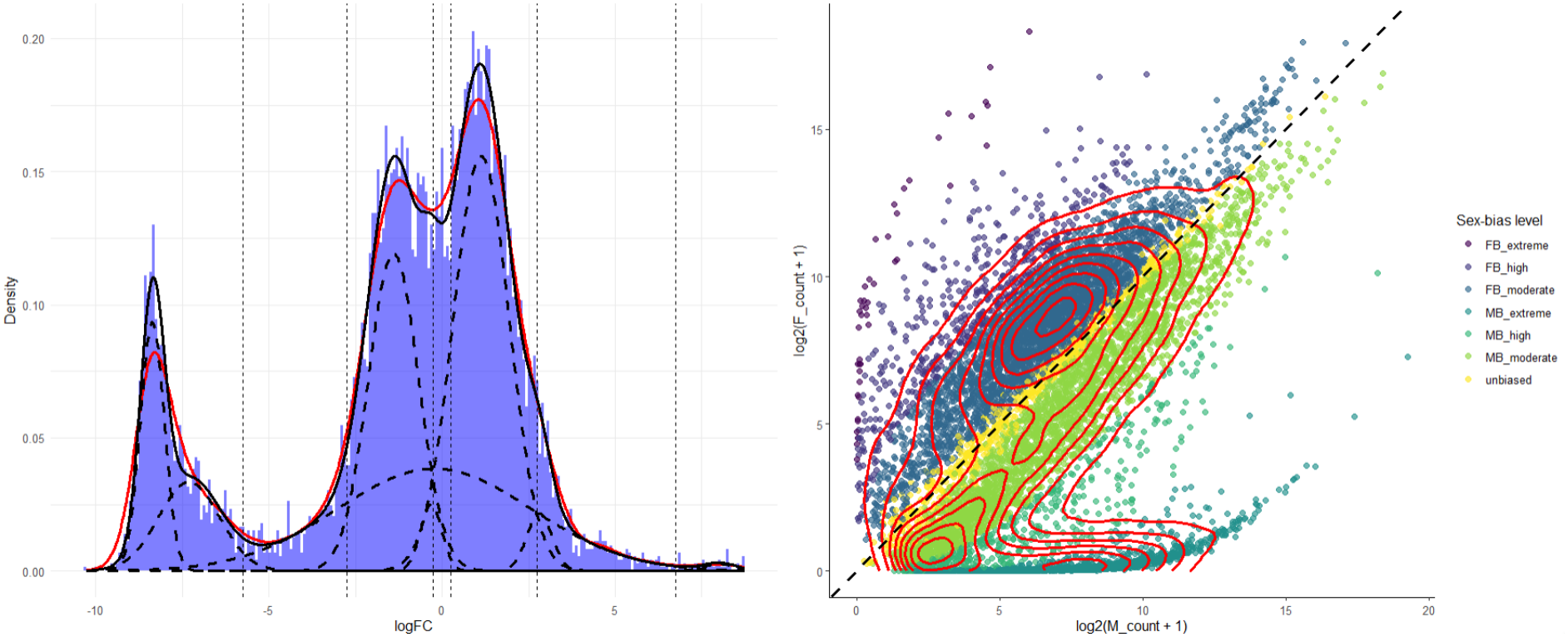
Empirical classification of sex-biased gene expression in parental lines. A) displays a density histogram of log₂ fold-changes in expression (log₂ female count – log₂ male count) for 9,564 autosomal genes. The red curve traces a kernel density estimate, while the black solid line shows the overall fit of a mixture of normal distributions and the black dashed lines delineate each component. Vertical grey dotted lines mark the intersections of those components at approximately –6.75, –2.75, –0.1, 0.1, 2.75, and 6.75; together with an FDR cutoff of 0.05, these empirically derived breakpoints define the thresholds for unbiased, moderate, high, and extreme female-biased (FB) or male-biased (MB)expression. B) plots log₂(male count + 1) against log₂(female count + 1) for the same genes, with each point coloured according to its bias category (“FB extreme,” “FB high,” “FB moderate,” “unbiased,” “MB moderate,” “MB high,” or “MB extreme”) as defined by the mixture-model thresholds. Red contour lines indicate empirical point density, and the black dashed diagonal marks equal expression in males and females. Together, these panels illustrate how data-driven thresholds, based on the fitted normal components, stratify genes into graded levels of sex-bias.

**Fig. 6.**
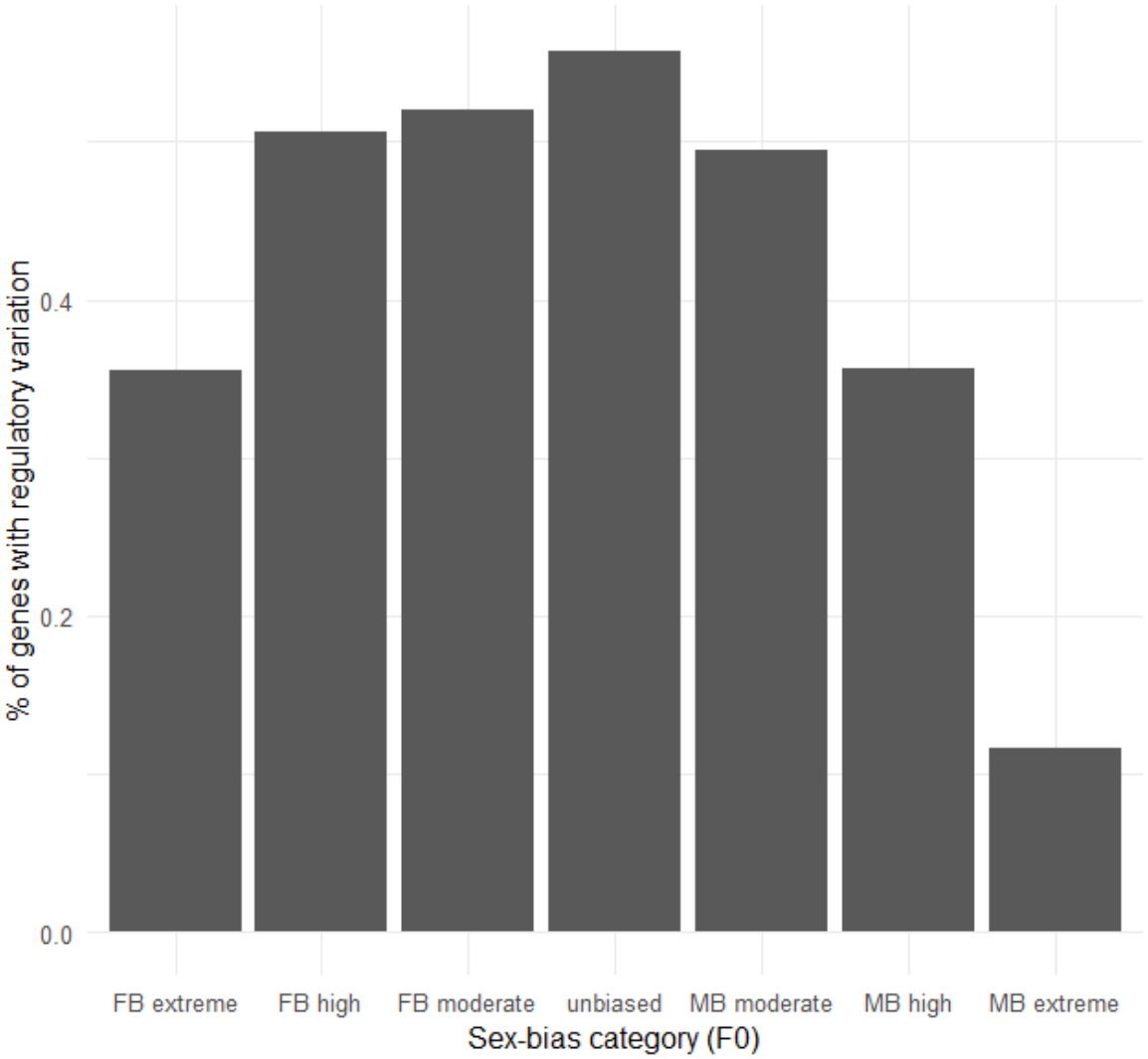
Proportion of genes exhibiting regulatory variation across sex-bias categories. For each gene, sex-bias in the parental (F0) generation was classified into one of seven categories; extreme female-biased (“FB extreme”), high female-biased (“FB high”), moderate female-biased (“FB moderate”), unbiased (“unbiased”), moderate male-biased (“MB moderate”), high male-biased (“MB high”), or extreme male-biased (“MB extreme”) based on a seven-component Gaussian mixture fit to F0 log₂FC(male/female) values. Within each category, we then calculated the proportion of genes showing any form of regulatory variation. The bars plot, for each sex-bias class on the x-axis, the percent of genes (y-axis) that carry regulatory variation. High proportions in the “FB moderate,” “unbiased,” and “MB moderate” bins indicate that moderately sex-biased and unbiased genes harbour more regulatory polymorphisms than highly (FB high/MB high) or extremely (FB extreme/MB extreme) sex-biased loci.

## Conclusion

In contrast to the classic paradigm, we observed that regulatory variation within a natural population of *D. serrata* is overwhelmingly dominated by *cis*-acting effects across both sex-independent and sex-dependent contexts. This suggests that despite the large mutational target size, pleiotropic burden actively constraints and purges *trans*-acting polymorphisms from standing variation . Consistent with findings in *D. melanogaster*, we also detected substantial sex-dependent *cis* variation (SDcis) (Massouras, et al. 2012; Mishra, et al. 2024; Puixeu, et al. 2023), while sex-dependent *trans* (SDtrans)effects were comparatively rare (Stocks, et al. 2015), likely reflecting this same asymmetry in pleiotropic cost. Crucially, both SDcis and SDtrans effects were predominantly sex-limited rather than sex-magnitude differences . Together, these results suggest that local *cis* regulatory DNA may not just be the substrate for long-term macroevolutionary divergence between species, but a fundamental mechanism where microevolutionary forces, like sexual conflict, are actively negotiated and resolved within populations.

## Methods

### Line selection

Lines were selected from the *Drosophila serrata* Genome Reference Panel (DsGRP), which originated from a single wild population in Brisbane, Australia (Reddiex, et al. 2018), To ensure parental lines were functionally fixed and to prevent within-line segregating variation from confounding allele-specific expression (ASE), we excluded any lines with greater than 1% residual heterozygosity. From the remaining homozygous lines, rather than choosing a random pair, we selected the two most genetically divergent lines (designated as A and B). This selection strategy was chosen to maximise genome-wide SNP density between parents, thereby maximising the number of informative heterozygous SNPs in the offspring required to quantify ASE and ensure the broadest possible coverage of regulatory variants across the autosomes.

### Fly husbandry

To control for density induced variation in fecundity and body size prior to crossing (Klepsatel, et al. 2018; Wittkopp, et al. 2006; Zou, et al. 2014), parental lines A and B were reared under standardised density (five mating pairs per replicate vial (n=5) on standard yeast media; two-day oviposition). Emergent virgins were collected and used to establish five replicate mating vials for each of four crosses: homotypic parental controls (A × A, B × B) and reciprocal heterotypic crosses (A × B, B × A), the latter enabling detection of parent-of-origin effects. Parents mated for two days before removal. Emergent F1 virgins were collected under light CO_2_ anaesthesia and held in single-sex groups of five per vial for five days to mature before RNA extraction.

### RNA extraction, sequencing and quality control

Virgin flies (10 per sex per cross) were snap-frozen in liquid nitrogen and homogenised for total RNA extraction via the standard Trizol protocol. Sequencing was performed by Novogene (Hong Kong) using Illumina NextSeq 150 bp paired-end technology (∼40-60 million reads per sample across 32 technically replicated libraries). All samples met quality standards (RIN > 7). Raw reads were quality-checked using FASTQC/MULTIQC (Andrews 2010; Ewels, et al. 2016) and mapped to the *D. serrata* reference genome (Allen, et al. 2017; Wang, et al. 2024) using HISAT2 (Kim, et al. 2015) (mean alignment rate 95.89%). Exonic, properly paired reads with mapping quality >= 20 were quantified using featureCounts (Liao, et al. 2014) (mean gene assignment rate 54.66%) using the Drosophila serrata Annotation Release 100 from NCBI. Technical replicates exhibited high agreement (99.97%) and were pooled. Genes were classified as expressed if its TMM-normalised counts per million (CPM) exceeded 1 >= 50% of samples via HTSFilter (Rau, et al. 2013), yielding 12,000 (9,564 autosomal).

To confirm the absence of parent-of-origin (POO) effects (cite Phil Trans) (Coolon, et al. 2012; Wittkopp, et al. 2006), total gene expression was compared between reciprocal F1 female heterozygotes using a linear mixed model fit via REML in SAS (PROC MIXED) (cite SAS) incorporating voom precision weights (cite VOOM) and RNA quality covariates (RIN, A260/280, A260/230). Restricting analysis to females ensured identical sex-chromosome and autosomal genotypes. Zero genes exhibited significant POO effects following FDR correction, confirming the absence of systemic POO variation in this dataset.

### Sex-biased gene expression

Total gene expression was quantified using single-reference HISAT alignments using featureCounts, as described above. Sex-biased expression was assessed using a linear mixed model in SAS (PROC MIXED) with TMM-normalised log_2_ CPM as the response variable. Fixed effects included sex and two surrogate variables (sv1 and sv2) derived from SVA (Leek and Storey 2007) to control for unmeasured batch variation. Models incorporated voom precision weights (Law, et al. 2014; Ritchie, et al. 2015) to model the RNA-seq mean-variance relationship.

Because relying only on multiple-test corrected p-values can classify the vast majority of genes as sex-biased, studies frequently pair FDR cutoffs with fold-change thresholds (Grath and Parsch 2016). Rather than imposing pre-defined fixed cutoffs, we empirically derived thresholds tailored to *D. serrata* by fitting a Guassian mixture model to parental log2 FC values using mixtools:normalmixEM in R (Benaglia, et al. 2009). Intersections between mixture components defined empirical breakpoints for moderate (±0.1), high (±2.75), and extreme (±6.75) sex-bias. Genes with FDR < 0.05 were assigned to these categories according to their log2 FC, whereas genes with FDR >= 0.05 or falling withing ±0.1 were classified as unbiased.

### Allele-specific gene expression

To quantify ASE while minimising mapping bias, reads were competitively mapped simultaneously to both parental genomes (Mishra, et al. 2024; Osada, et al. 2017; Suvorov, et al. 2013) and assigned to the best-matching allele.

#### Parental reference genomes

Whole-genome sequencing reads for parental lines A and B (NCBI Bioproject PRJNA419238;SRAs SAMN08045954 and SRS2714411) were aligned to the *D. serrata* reference genome (RefSeq GCF_002093755.2; Hi-C scaffolded (Allen, et al. 2017; Wang, et al. 2024)) using BWA-MEM (v0.7.17) and processed with Samtools (Li 2013; Li and Durbin 2009). Single nucleotide polymorphism (SNP) were called using Bcftools mpileup (v1.12)(Li 2011) applying minimum base quality (q >= 20) and mapping quality (Q >= 20) filters and excluding indels. Variants were subsequently filtered using Bcftools filter (version 1.12) to retain high-confidence SNPs with read depth between 5x and the 99th depth percentile, and a minimum call confidence of 99% (QUAL >= 20). Filtered variants were incorporated into the reference genome using GATK FastaAlternateReferenceMaker (version 4.2.0.0) (McKenna, et al. 2010) to generate parental line-specific consensus FASTA files. Scaffold headers were prefixed by parental line ID and concatenated into a single dual-reference FASTA for competitive mapping.

#### Competitive mapping

RNA-seq reads were aligned to the combined parental dual-reference genome using HISAT2 (version 2.2.1) (Kim, et al. 2015). To retain only high-confidence, allele-specific alignments and eliminate non-informative or ambiguously mapped reads lacking SNPs, alignments were filtered using using Samtools (Li, et al. 2009) requiring a minimum mapping quality threshold of 20 (MAPQ >= 20; 99% confidence).

#### Quantifying allele-specific gene expression (ASE)

To quantify ASE at the fixed homozygous differences, competitively mapped BAM files were processed using GATK ASEReadCounter (McKenna, et al. 2010). Because ASEReadCounter requires a single heterozygous VCF input to distinguish alleles, parental SNP calls were merged bcftools, filtered for fixed differences using SnpSift (Cingolani, et al. 2012), and reformatted via a custom Perl script into a pseudo-heterozygous VCF (Line A as reference, Line B as alternative). Allele-specific read counts at these marker SNPs were then quantified applying a minimum mapping quality score of 20 (99% confidence) and a minimum base quality score of 20 (99% confidence).

### Mapping bias

To address potential mapping bias caused by unreliable SNPs in our allele-specific expression (ASE) analysis, we employed a three-pronged approach: 1) removal of unreliable SNPs based on DNA-seq mapping in the parental lines, 2) omission of SNPs in UTRs or putative introns, and 3) empirically-based simulation of RNA-seq that should exhibit zero ASE if there is no mapping bias. Overall, this resulted in the omission of 30,214 unreliable SNPs (32.7%) and 1,461 genes (16.6%).

#### Removal of unreliable SNPs based on DNA-seq mapping of the parental lines

To exclude SNPs near regions of poor mapping quality, bedtools (Quinlan and Hall 2010) was used to extract parental DNA mapping depth (DP) and mapping quality (MQ).

Regions >= 5 bp with DP < 5 or MQ < 20 were flagged as poor mapping regions. After converting genomic positions into exonic gene-space, we excluded any SNPs within 800 bp of a poor mapping region. Applied independently to both parental lines, this filter removed 3,071 SNPs (3.33%) in line A and 3,246 SNPs (3.52%) in line B, overall excluding 4,711 SNPs (5.10%) and 224 genes (2.54%).

#### Omission of SNPs in UTRs or putative introns

To restrict analyses to robust coding variation, non-coding variants were excluded. SNPs within mRNAs but outside coding sequence (CDS) were flagged as UTR, removing 16,341 SNPs (17.70%) and 451genes (5.11%). Additionally, to resolve annotation discrepancies and exclude putative intronic regions, we required consensus CDS classification between our MAKER annotation (Allen, et al. 2017; Cantarel, et al.) and the NCBI RefSeq annotation (Release 100). SNPs lacking consensus CDS status across both annotations were omitted, excluding 2,977 SNPs (3.22%) and 108 genes (1.22%).

#### Empirically-based simulation of RNA-seq

The final approach to detect potential mapping involved simulating 32 RNA-seq samples using Polyester (Frazee, et al. 2015), matching empirical library specifications (150 bp paired-end, strandedness, sample-specific fragment length distributions, parental consensus FASTAs, and NCBI GFF transcript coordinates). Zero ASE was simulated by generating equal expression (1,000 reads per allele) for both parental alleles, ensuring any observed allelic reflected technical mapping bias. Simulated reads were processed through our competitive mapping and ASE pipeline. SNPs displaying mapping bias, conservatively defined as a difference of >= 1 read between alleles in any simulated sample, were excluded, removing 9,214 SNPs (9.97%) and 397 genes (4.5%).

### Linear Mixed Modelling of *cis* regulation

To partition main *cis*-regulatory effects and sex-dependent *cis* interactions (SDcis) across autosomal marker SNPs in F1 heterozygotes (crosses AB and BA), the following linear mixed model was deployed in SAS PROC MIXED (SAS Institute 2013):

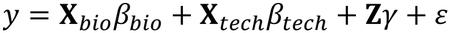

Where *y* is a vector of TMM-normalised log_2_ counts (Robinson and Oshlack 2010), **X***_bio_* and **X***_tech_* are design matrices for fixed effects of interest and technical covariates, respectively, **Z** is the design matrix for random effects. The vector of biological fixed effects of interest was defined as:

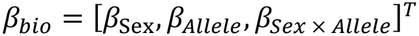

Here, *β*_Sex_ estimates the overall difference in expression between the sexes, *β_Allele_* estimates overall *cis*-regulatory variation, and *β_Sex_* _×_ *_Allele_* estimates sex-dependent *cis* regulation (SDcis). Technical fixed covariates (*β_tec_*_ℎ_) accounted for multi-SNP genes (median 7, mean 10 SNPs/gene), RNA quality metrics (A260A280, A260A230, and RIN), and two surrogate variables (sv1, sv2) (Leek 2014; Leek and Storey 2007). This framework assumed a shared identical *trans* environment (Landry, et al. 2005; McManus, et al. 2010; Wittkopp, et al. 2004) and negligible *cis*-by-*trans* interactions (Signor and Nuzhdin 2018). Random effects (*γ*) included sample using a Toeplitz covariance structure to account for non-independence of alleles A and B measured within the same individuals, and similarly, extraction batch with a variance components (VC) structure, and the unexplained error (*ε*). Models incorporated voom precision weights (Law, et al. 2014; Ritchie, et al. 2015). Statistical significance was evaluated by applying a 5% FDR threshold to a Type III test of fixed effects. For genes with significant sex-by-allele interactions (*β_Sex_* _×_ *_Allele_*), model-based sex-specific contrast estimates and 95% confidence intervals were evaluated to classify regulatory patterns (e.g. sex-limited or opposite-direction). This strategy allowed us to more accurately capture complex interaction patterns and sex-specific regulatory effects while maintaining the integrity of our global FDR control at the interaction level.

### Linear Mixed Modelling of *trans* regulation

To partition *trans*-regulatory variation, the *cis* model was expanded by combining F0 parental homozygote data with F1 heterozygotes. Because F0 parentals express alleles in divergent *trans* environments, difference between them could be due to *cis* and/or *trans* whereas F1 offspring share a common trans environment (difference are *cis* only). Therefore, the difference in ASE between generations (captured by an allele-by-generation interaction) is interpreted as being attributable to *trans*-regulatory effects (Landry, et al. 2005; McManus, et al. 2010; Wittkopp, et al. 2004) and sex-dependent *trans* (SDtrans) are detected by a three-way interaction (sex-by-allele-by-generation). Subsequently, the biological parameter vector from the *cis* model expanded to become:

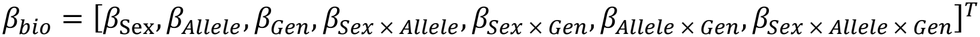

Here, the two-way interaction *β_Allele_* _×_ *_Gen_* estimates main *trans*-regulatory effects, and the three-way interaction *β_Sex_* _×_ *_Allele_* _×_ *_Gen_* estimates sex-dependent *trans* regulation (SDtrans). Technical covariates (*β_tec_*_ℎ_), random covariance structures (*γ* + *ε*), voom precision weights, 5% FDR cutoffs, and 95% C.I. contrast classifications mirrored the cis model.

## Acknowledgements

We thank Nicholas Appleton for assistance with fly husbandry and RNA extraction, and [Name(s)] for helpful comments on an earlier version of this manuscript. This work was supported by resources provided by The University of Queensland Research Computing Centre’s Bunya supercomputer (Centre 2024), with funding from The University of Queensland, Brisbane, Australia.

## Data availability

Previously published whole-genome sequencing reads for the two parental *Drosophila serrata* lines are available in the NCBI Sequence Read Archive (SRA) under BioProject accession PRJNA419238 (accessions SAMN08045954 and SRS2714411). The *D. serrata* reference genome assembly (GCF_002093755.2) and Annotation Release 100 are publicly available through NCBI RefSeq. The newly generated RNA-seq reads from the parental and reciprocal crosses are currently being deposited in SRA, and the corresponding BioProject and SRA accession numbers will be provided prior to publication.

## REFERENCES

Allen SL, Delaney EK, Kopp A, Chenoweth SF 2017. Single-Molecule Sequencing of the *Drosophila serrata* Genome. G3 (Bethesda) 7: 781–788. doi: 10.1534/g3.116.037598

Andrews S 2010. FastQC: A quality control tool for high throughput sequence data. Reference Source.

Bao Y, et al. 2019. Unraveling cis and trans regulatory evolution during cotton domestication. Nat Commun 10: 5399. doi: 10.1038/s41467-019-13386-w

Benaglia T, Chauveau D, Hunter DR, Young D 2009. mixtools: AnRPackage for Analyzing Finite Mixture Models. Journal of Statistical Software 32: 1–29. doi: 10.18637/jss.v032.i06

Bonduriansky R, Chenoweth SF 2009. Intralocus sexual conflict. Trends in Ecology & Evolution 24: 280–288. doi: 10.1016/j.tree.2008.12.005

Cantarel BL, et al. 2008. MAKER: an easy-to-use annotation pipeline designed for emerging model organism genomes. Genome Res 18: 188–196. doi: 10.1101/gr.6743907

Carroll SB 2005. Evolution at two levels: on genes and form. PLoS Biol 3: e245. doi: 10.1371/journal.pbio.0030245

Centre TUoQRC. 2024. Bunya supercomputer. In. Brisbane, Queensland, Australia.

Cheng C, Kirkpatrick M 2016. Sex-Specific Selection and Sex-Biased Gene Expression in Humans and Flies. PLoS Genet 12: e1006170. doi: 10.1371/journal.pgen.1006170

Cingolani P, et al. 2012. Using Drosophila melanogaster as a Model for Genotoxic Chemical Mutational Studies with a New Program, SnpSift. Front Genet 3: 35. doi: 10.3389/fgene.2012.00035

Coolon JD, McManus CJ, Stevenson KR, Graveley BR, Wittkopp PJ 2014. Tempo and mode of regulatory evolution in Drosophila. Genome Res 24: 797–808. doi: 10.1101/gr.163014.113

Coolon JD, Stevenson KR, McManus CJ, Graveley BR, Wittkopp PJ 2012. Genomic imprinting absent in Drosophila melanogaster adult females. Cell Rep 2: 69–75. doi: 10.1016/j.celrep.2012.06.013

Durkin SM, Nachman MW 2025. Intraspecific gene regulation in cis- and trans. Evolution 79: 499–509. doi: 10.1093/evolut/qpaf014

Ellegren H, Parsch J 2007. The evolution of sex-biased genes and sex-biased gene expression. Nat Rev Genet 8: 689–698. doi: 10.1038/nrg2167

Emerson JJ, Li WH 2010. The genetic basis of evolutionary change in gene expression levels. Philos Trans R Soc Lond B Biol Sci 365: 2581–2590. doi: 10.1098/rstb.2010.0005

Ewels P, Magnusson M, Lundin S, Kaller M 2016. MultiQC: summarize analysis results for multiple tools and samples in a single report. Bioinformatics 32: 3047–3048. doi: 10.1093/bioinformatics/btw354

Fear JM, et al. 2016. Buffering of Genetic Regulatory Networks in Drosophila melanogaster. Genetics 203: 1177–1190. doi: 10.1534/genetics.116.188797

Fraser HB 2019. Improving Estimates of Compensatory cis-trans Regulatory Divergence. Trends Genet 35: 3–5. doi: 10.1016/j.tig.2018.09.003

Frazee AC, Jaffe AE, Langmead B, Leek JT 2015. Polyester: simulating RNA-seq datasets with differential transcript expression. Bioinformatics 31: 2778–2784. doi: 10.1093/bioinformatics/btv272

Gelman A, Stern H 2006. The Difference Between “Significant” and “Not Significant” is not Itself Statistically Significant. The American Statistician 60: 328–331. doi: 10.1198/000313006x152649

Goncalves A, et al. 2012. Extensive compensatory cis-trans regulation in the evolution of mouse gene expression. Genome Res 22: 2376–2384. doi: 10.1101/gr.142281.112

Grath S, Parsch J 2016. Sex-Biased Gene Expression. Annu Rev Genet 50: 29–44. doi: 10.1146/annurev-genet-120215-035429

Grieshop K, Arnqvist G 2018. Sex-specific dominance reversal of genetic variation for fitness. PLoS Biol 16: e2006810. doi: 10.1371/journal.pbio.2006810

Grieshop K, Ho EKH, Kasimatis KR 2024. Dominance reversals: the resolution of genetic conflict and maintenance of genetic variation. Proc Biol Sci 291: 20232816. doi: 10.1098/rspb.2023.2816

Grieshop K, et al. 2025. Expression Divergence in Response to Sex-biased Selection. Mol Biol Evol 42. doi: 10.1093/molbev/msaf099

Heo M, Leon AC 2010. Sample sizes required to detect two-way and three-way interactions involving slope differences in mixed-effects linear models. J Biopharm Stat 20: 787–802. doi: 10.1080/10543401003618819

Hill MS, Vande Zande P, Wittkopp PJ 2021. Molecular and evolutionary processes generating variation in gene expression. Nat Rev Genet 22: 203–215. doi: 10.1038/s41576-020-00304-w

Hodgins-Davis A, Rice DP, Townsend JP 2015. Gene Expression Evolves under a House-of-Cards Model of Stabilizing Selection. Mol Biol Evol 32: 2130–2140. doi: 10.1093/molbev/msv094

Ingleby FC, Flis I, Morrow EH 2014. Sex-biased gene expression and sexual conflict throughout development. Cold Spring Harb Perspect Biol 7: a017632. doi: 10.1101/cshperspect.a017632

Jordan CY, Charlesworth D 2012. The potential for sexually antagonistic polymorphism in different genome regions. Evolution 66: 505–516. doi: 10.1111/j.1558-5646.2011.01448.x

Kalra S, Lanno S, Sanchez G, Coolon JD 2024. cis- and trans-regulatory contributions to a hierarchy of factors influencing gene expression variation. Commun Biol 7: 1563. doi: 10.1038/s42003-024-07255-6

Kim D, Langmead B, Salzberg SL 2015. HISAT: a fast spliced aligner with low memory requirements. Nat Methods 12: 357–360. doi: 10.1038/nmeth.3317

King MC, Wilson AC 1975. Evolution at two levels in humans and chimpanzees. Science 188: 107–116. doi: 10.1126/science.1090005

Klepsatel P, Prochazka E, Galikova M 2018. Crowding of Drosophila larvae affects lifespan and other life-history traits via reduced availability of dietary yeast. Exp Gerontol 110: 298–308. doi: 10.1016/j.exger.2018.06.016

Landry CR, et al. 2005. Compensatory cis-trans evolution and the dysregulation of gene expression in interspecific hybrids of Drosophila. Genetics 171: 1813–1822. doi: 10.1534/genetics.105.047449

Law CW, Chen Y, Shi W, Smyth GK 2014. voom: Precision weights unlock linear model analysis tools for RNA-seq read counts. Genome Biol 15: R29. doi: 10.1186/gb-2014-15-2-r29

Leek JT 2014. svaseq: removing batch effects and other unwanted noise from sequencing data. Nucleic Acids Res 42: e161. doi: 10.1093/nar/gku864

Leek JT, Storey JD 2007. Capturing heterogeneity in gene expression studies by surrogate variable analysis. PLoS Genet 3: 1724–1735. doi: 10.1371/journal.pgen.0030161

Leon AC, Heo M 2009. Sample Sizes Required to Detect Interactions between Two Binary Fixed-Effects in a Mixed-Effects Linear Regression Model. Comput Stat Data Anal 53: 603–608. doi: 10.1016/j.csda.2008.06.010

Li H 2013. Aligning sequence reads, clone sequences and assembly contigs with BWA-MEM. arXiv preprint arXiv:1303.3997.

Li H 2011. A statistical framework for SNP calling, mutation discovery, association mapping and population genetical parameter estimation from sequencing data. Bioinformatics 27: 2987–2993. doi: 10.1093/bioinformatics/btr509

Li H, Durbin R 2009. Fast and accurate short read alignment with Burrows-Wheeler transform. Bioinformatics 25: 1754–1760. doi: 10.1093/bioinformatics/btp324

Li H, et al. 2009. The Sequence Alignment/Map format and SAMtools. Bioinformatics 25: 2078–2079. doi: 10.1093/bioinformatics/btp352

Liao Y, Smyth GK, Shi W 2014. featureCounts: an efficient general purpose program for assigning sequence reads to genomic features. Bioinformatics 30: 923–930. doi: 10.1093/bioinformatics/btt656

Lovell JT, et al. 2018. The genomic landscape of molecular responses to natural drought stress in Panicum hallii. Nat Commun 9: 5213. doi: 10.1038/s41467-018-07669-x

Massouras A, et al. 2012. Genomic variation and its impact on gene expression in Drosophila melanogaster. PLoS Genet 8: e1003055. doi: 10.1371/journal.pgen.1003055

Mattioli K, et al. 2020. Cis and trans effects differentially contribute to the evolution of promoters and enhancers. Genome Biol 21: 210. doi: 10.1186/s13059-020-02110-3

McKenna A, et al. 2010. The Genome Analysis Toolkit: a MapReduce framework for analyzing next-generation DNA sequencing data. Genome Res 20: 1297–1303. doi: 10.1101/gr.107524.110

McManus CJ, et al. 2010. Regulatory divergence in Drosophila revealed by mRNA-seq. Genome Res 20: 816–825. doi: 10.1101/gr.102491.109

Metzger BPH, Wittkopp PJ, Coolon JD 2017. Evolutionary Dynamics of Regulatory Changes Underlying Gene Expression Divergence among Saccharomyces Species. Genome Biol Evol 9: 843–854. doi: 10.1093/gbe/evx035

Mishra P, Barrera TS, Grieshop K, Agrawal AF 2024. Cis-regulatory Variation in Relation to Sex and Sexual Dimorphism in Drosophila melanogaster. Genome Biol Evol 16. doi: 10.1093/gbe/evae234

Osada N, Miyagi R, Takahashi A 2017. Cis- and Trans-regulatory Effects on Gene Expression in a Natural Population of Drosophila melanogaster. Genetics 206: 2139–2148. doi: 10.1534/genetics.117.201459

Parker GA, Partridge L 1998. Sexual conflict and speciation. Philos Trans R Soc Lond B Biol Sci 353: 261–274. doi: 10.1098/rstb.1998.0208

Parsch J, Ellegren H 2013. The evolutionary causes and consequences of sex-biased gene expression. Nat Rev Genet 14: 83–87. doi: 10.1038/nrg3376

Pennell TM, Mank JE, Alonzo SH, Hosken DJ 2024. On the resolution of sexual conflict over shared traits. Proc Biol Sci 291: 20240438. doi: 10.1098/rspb.2024.0438

Price PD, Parkus SM, Wright AE 2023. Recent progress in understanding the genomic architecture of sexual conflict. Curr Opin Genet Dev 80: 102047. doi: 10.1016/j.gde.2023.102047

Puixeu G, Macon A, Vicoso B 2023. Sex-specific estimation of cis and trans regulation of gene expression in heads and gonads of Drosophila melanogaster. 93 (Bethesda) 13. doi: 10.1093/g3journal/jkad121

Quinlan AR, Hall IM 2010. BEDTools: a flexible suite of utilities for comparing genomic features. Bioinformatics 26: 841–842. doi: 10.1093/bioinformatics/btq033

Rau A, Gallopin M, Celeux G, Jaffrezic F 2013. Data-based filtering for replicated high-throughput transcriptome sequencing experiments. Bioinformatics 29: 2146–2152. doi: 10.1093/bioinformatics/btt350

Reddiex AJ, Allen SL, Chenoweth SF 2018. A Genomic Reference Panel for Drosophila serrata. 93 (Bethesda) 8: 1335–1346. doi: 10.1534/g3.117.300487

Reid JM 2022. Intrinsic emergence and modulation of sex-specific dominance reversals in threshold traits. Evolution 76: 1924–1941. doi: 10.1111/evo.14563

Rice WR 1984. Sex Chromosomes and the Evolution of Sexual Dimorphism. Evolution 38: 735–742. doi: 10.1111/j.1558-5646.1984.tb00346.x

Ritchie ME, et al. 2015. limma powers differential expression analyses for RNA-sequencing and microarray studies. Nucleic Acids Res 43: e47. doi: 10.1093/nar/gkv007

Robinson MD, Oshlack A 2010. A scaling normalization method for differential expression analysis of RNA-seq data. Genome Biol 11: R25. doi: 10.1186/gb-2010-11-3-r25

SAS Institute. 2013. SAS/STAT 13.1 User’s Guide. Cary, NC: SAS Institute.

Schaefke B, et al. 2013. Inheritance of gene expression level and selective constraints on trans- and cis-regulatory changes in yeast. Mol Biol Evol 30: 2121–2133. doi: 10.1093/molbev/mst114

Schiffer M, Carew ME, Hoffmann AA 2004. Molecular, morphological and behavioural data reveal the presence of a cryptic species in the widely studied Drosophila serrata species complex. J Evol Biol 17: 430–442. doi: 10.1046/j.1420-9101.2003.00657.x

Signor SA, Nuzhdin SV 2019. Compensatory Evolution of Gene Expression. Trends Genet 35: 890–891. doi: 10.1016/j.tig.2019.09.008

Signor SA, Nuzhdin SV 2018. The Evolution of Gene Expression in cis and trans. Trends Genet 34: 532–544. doi: 10.1016/j.tig.2018.03.007

Stocks M, Dean R, Rogell B, Friberg U 2015. Sex-specific trans-regulatory variation on the Drosophila melanogaster X chromosome. PLoS Genet 11: e1005015. doi: 10.1371/journal.pgen.1005015

Suvorov A, et al. 2013. Intra-specific regulatory variation in Drosophila pseudoobscura. PLoS One 8: e83547. doi: 10.1371/journal.pone.0083547

Szamecz B, et al. 2014. The genomic landscape of compensatory evolution. PLoS Biol 12: e1001935. doi: 10.1371/journal.pbio.1001935

van Doorn GS 2009. Intralocus sexual conflict. Ann N Y Acad Sci 1168: 52–71. doi: 10.1111/j.1749-6632.2009.04573.x

Vande Zande P, Hill MS, Wittkopp PJ 2022. Pleiotropic effects of trans-regulatory mutations on fitness and gene expression. Science 377: 105–109. doi: 10.1126/science.abj7185

Wang Q, et al. 2019. Evolution of cis- and trans-regulatory divergence in the chicken genome between two contrasting breeds analyzed using three tissue types at one-day-old. BMC Genomics 20: 933. doi: 10.1186/s12864-019-6342-5

Wang Y, Allen SL, Reddiex AJ, Chenoweth SF 2024. The impacts of positive selection on genomic variation in Drosophila serrata: Insights from a deep learning approach. Mol Ecol 33: e17499. doi: 10.1111/mec.17499

Wittkopp PJ, Haerum BK, Clark AG 2004. Evolutionary changes in cis and trans gene regulation. Nature 430: 85–88. doi: 10.1038/nature02698

Wittkopp PJ, Haerum BK, Clark AG 2006. Parent-of-origin effects on mRNA expression in Drosophila melanogaster not caused by genomic imprinting. Genetics 173: 1817–1821. doi: 10.1534/genetics.105.054684

Wittkopp PJ, Haerum BK, Clark AG 2008. Regulatory changes underlying expression differences within and between Drosophila species. Nature Genetics 40: 346–350. doi: 10.1038/ng.77

Wittkopp PJ, Kalay G 2011. Cis-regulatory elements: molecular mechanisms and evolutionary processes underlying divergence. Nat Rev Genet 13: 59–69. doi: 10.1038/nrg3095

Wray GA, et al. 2003. The evolution of transcriptional regulation in eukaryotes. Mol Biol Evol 20: 1377–1419. doi: 10.1093/molbev/msg140

Zhang X, Emerson JJ 2019. Inferring Compensatory Evolution of cis- and trans-Regulatory Variation. Trends Genet 35: 1–3. doi: 10.1016/j.tig.2018.11.003

Zou F, et al. 2014. A novel statistical approach for jointly analyzing RNA-Seq data from F1 reciprocal crosses and inbred lines. Genetics 197: 389–399. doi: 10.1534/genetics.113.160119

